# Modulating Adipose Cells and Tissues via Audible Range of Acoustic Stimulation

**DOI:** 10.64898/2026.11.29.770077

**Authors:** Masahiro Kumeta, Hiroki Nagatomo, Nao Hirose, Atsuhiko Ichimura

## Abstract

Acoustic waves are a ubiquitous form of physical energy present in the environment and within body tissues. Our previous research elucidated cellular responses to acoustic stimulation, which influence gene expression, metabolic processes, morphological regulation, and stromal cell differentiation activities. In the present study, we focused on adipose cells, which exhibited notable sensitivity to acoustic stimulation. We employed 3T3-L1 preadipocytes to screen various acoustic conditions and identified low and high frequency ranges peaking at 100 Hz and 10 kHz, respectively, as effective in suppressing adipocyte differentiation. To evaluate the effects *in vivo*, we used a mouse obesity model in conjunction with acoustic stimulation. Anesthetized mice were exposed to 10 kHz acoustic transmission at 100 Pa for one hour per day using a vibrational device over a six-week period. Analysis of the dissected adipose tissues revealed a statistically significant suppression of adipocyte hypertrophy and a reduction in the expression of several adipogenesis marker genes. Collectively, this study demonstrates that acoustic transmission within the audible range can modulate adipocytes *in vivo*, paving the way for the development of non-invasive tissue control technologies utilizing acoustic stimulation.

## Introduction

Acoustic waves are a ubiquitous form of physical energy in the environment. They transmit compressional mechanical waves through substances at the speed of sound, which is approximately 340 m/s in air and 1,500 m/s in water. Several types of acoustic waves exist within the body, including waves generated internally (e.g., from heartbeats and vocal cord vibrations), transmitted from external sound sources, and generated by physical contact or impact. For instance, external noise from a loudspeaker transmits several pascals (Pa) of pressure deep inside the body tissues, as directly measured in sheep models^1^. Physical contact generates substantially higher pressure within the body, reaching up to several hundred kilopascals at maximum, as revealed by simulation analyses mimicking normal human exercise^2^. Acoustic simulation studies utilizing a human whole-body voxel model have demonstrated the immediate and extensive propagation of acoustic waves throughout body tissues on the order of milliseconds^3^. Collectively, these findings suggest that cells in living tissues are constantly exposed to several kPa of acoustic pressure in a physiological environment; however, their biological significance remains poorly understood.

We have previously established a direct acoustic stimulation system for cultured cells utilizing a vibrational transducer attached to a plastic diaphragm to directly generate acoustic waves in the culture medium^2^. Applying quantitatively controlled acoustic stimulation induced a set of cellular responses, which activate signal transduction at focal adhesion sites and influence gene expression, metabolic processes, morphological regulation, and cell differentiation activities^2^. Given that different acoustic stimuli induced distinct cellular responses, and different cell types exhibited varying responses, it is suggested that cells can ‘distinguish’ acoustic waves and possess mechanisms to induce specific responses. Stromal cells exhibited high sensitivity to acoustic stimulation, and adipocytes showed notably high and immediate responses among them.

Adipocytes, along with adipose-derived stem cells, exhibit mechanosensitive property^4^. Mechanical forces, such as tension, matrix stiffness, and shear stress from the extracellular environment alter cell morphology and downstream signalling pathways, and affect adipocyte activities^5^. Previous studies utilizing various types of cell culture scaffolds revealed that the mechanical environment exhibits a dual effect on adipogenesis; cyclic stretching, compression, and vibration suppress adipocyte differentiation, whereas static stretch induces it^6-9^. The transient application of low-energy shock waves is also known to suppress adipogenesis, as it suppressed adipocyte differentiation marker genes and lipid accumulation in differentiating 3T3-L1 preadipocytes^10^. The effects of the mechanical environment on adipocytes are not limited to differentiation but also include other activities, such as insulin sensitivity and inflammatory response^11,12^. These studies revealed that adipocytes are dynamic mechanosensitive cells that respond to a variety of mechanical forces through complex environmental sensing systems.

Based on these findings, the present study focused on the responses of adipocytes and adipose tissue to acoustic stimulation, conducting analyses using both cultured cells and mouse models of obesity. The insights gained from this study are expected to lead to the development of innovative next-generation biotechnologies for non-invasive control of adipose tissue *in vivo*.

## Results

### Screening of frequencies efficient in suppressing 3T3-L1 differentiation

We have previously revealed that 3T3-L1 preadipocytes are highly sensitive to acoustic stimulation, as they exhibit notably high and immediate activation of the focal adhesion-linked acoustic signal transduction pathway compared to other cell types, and their differentiation into matured adipocytes is suppressed by continuous and periodic 440 Hz acoustic stimulation at 100 Pa^2^. To optimize the acoustic conditions for efficient suppression of adipocyte differentiation, frequencies ranging from 20 Hz to 20 kHz, which cover the entire audible range, were picked up for screening. A previously established direct sound emission system was used to deliver acoustic waves of 20/50/100/200/500/1k/2k/5k/10k/20k Hz at 100 Pa for 1 h on 3T3-L1 cells under differentiation culture. After 24 h, the expression levels of two adipocyte differentiation marker genes, CCAAT/enhancer-binding protein α (*Cebpa*) and peroxisome proliferator-activated receptor γ (*Pparg*), were analyzed using reverse-transcription coupled real-time quantitative PCR (RT-qPCR). The results demonstrated the suppressive effect of acoustic stimulation on these two genes at low-(20-100 Hz) and high (10-20 kHz) frequency ranges (Fig.1a). A statistically significant effect was observed on day 4 samples, for which the same 1 h acoustic stimulation was repeated every day, demonstrating that both 50 Hz and 10 kHz stimulations significantly suppressed adipocyte differentiation genes (Fig.1b). Considering the available frequency of the system described later, a stimulation frequency of 10 kHz was selected for the following analyses. The suppressive effect of the 10 kHz acoustic stimulation was also confirmed on days 7 and 14 (Fig.1c), suggesting a significant delay in adipocyte differentiation by the periodic stimulation of the acoustic wave of this frequency.

**Fig. 1.**
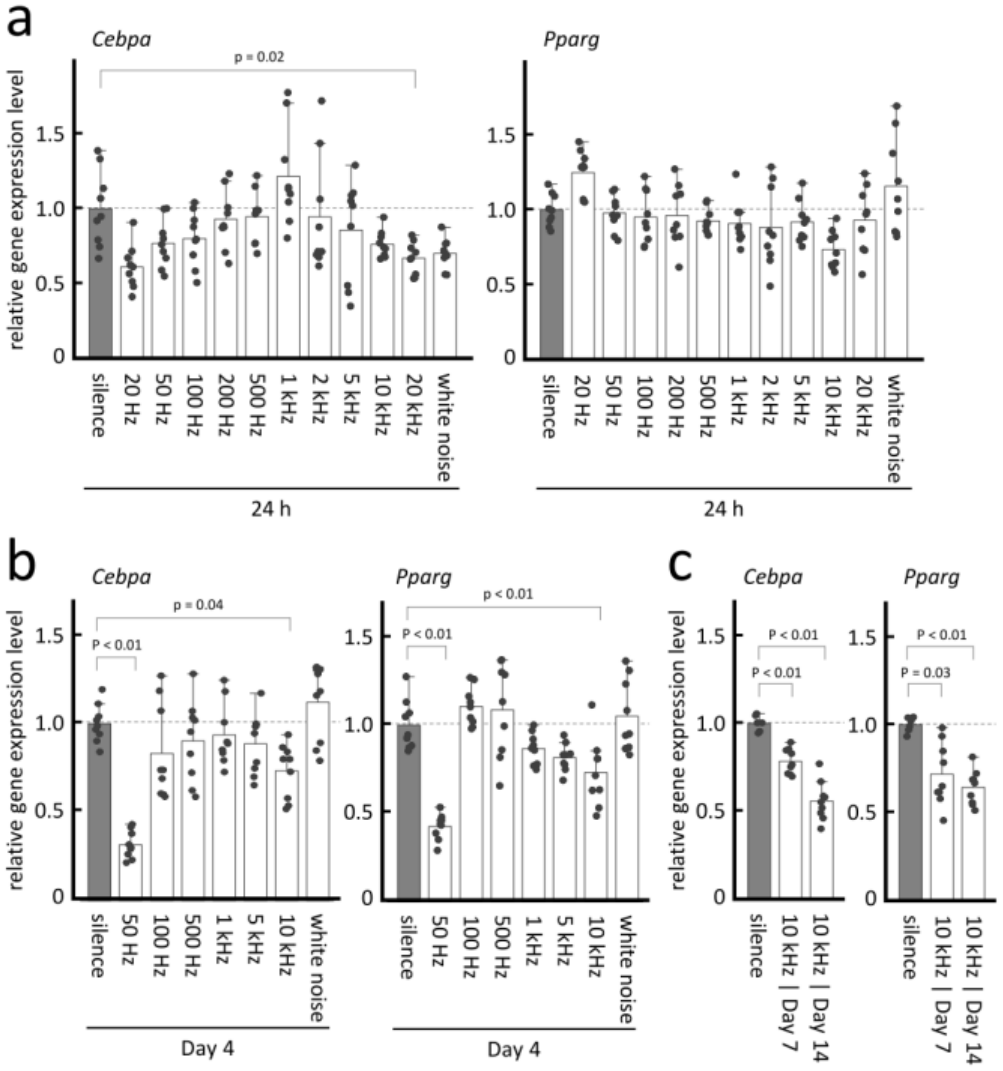
Screening of different frequencies effective for suppressing adipogenesis marker genes. **a**. Ten different frequencies (20, 50, 100, 200, 500, 1 k, 2 k, 5 k, 10 k, 20 k Hz) of sine-wave acoustic waves and white noise were transmitted to 3T3-L1 cells under differentiation culture at 100 Pa intensity for 1 h. After 24 h, total RNA was extracted and subjected to gene expression analysis of two adipogenesis markers, *Cebpa* and *Pparg*, by RT-qPCR. Bars represent +SD from 3 biological replicates of ≥3 independent experiments, and statistical significance compared with silence (gray) was evaluated using one-way ANOVA followed by Tukey-Kramer’s test. **b**. Relative expression levels of *Cebpa* and *Pparg* in 3T3-L1 cells at day 4 under differentiation culture, subjected to 1 h of acoustic stimulation with the indicated frequencies every day. Quantification and statistical analyses were performed in the same way with a. **c**. Relative expression level of *Cebpa* and *Pparg* of 3T3-L1 cells at day 7 and 14 using 10 kHz acoustic stimulation. Quantification and statistical analyses were performed in the same way with a.

### Set up of the acoustic system for mice

To transmit acoustic stimulation directly to adipose cells in living mice, we set up a body-attached acoustic stimulation device. Several different types of conventional earphones were screened by measuring the acoustic wave transmitted in water through dissected mouse abdominal skin, and the applied pressure was analyzed based on the amplitude measured by the hydrophone (Fig.2a). A bone-conduction earphone that showed the highest efficiency of acoustic transmission was selected. The frequency response of the earphone was analyzed by emitting different frequencies with a constant output power, and revealed that the frequency from 4 kHz to 16 kHz as the efficient output range (Fig.2b). Considering the above-mentioned effective frequency for adipocytes, 10 kHz was selected as the stimulation frequency.

**Fig. 2.**
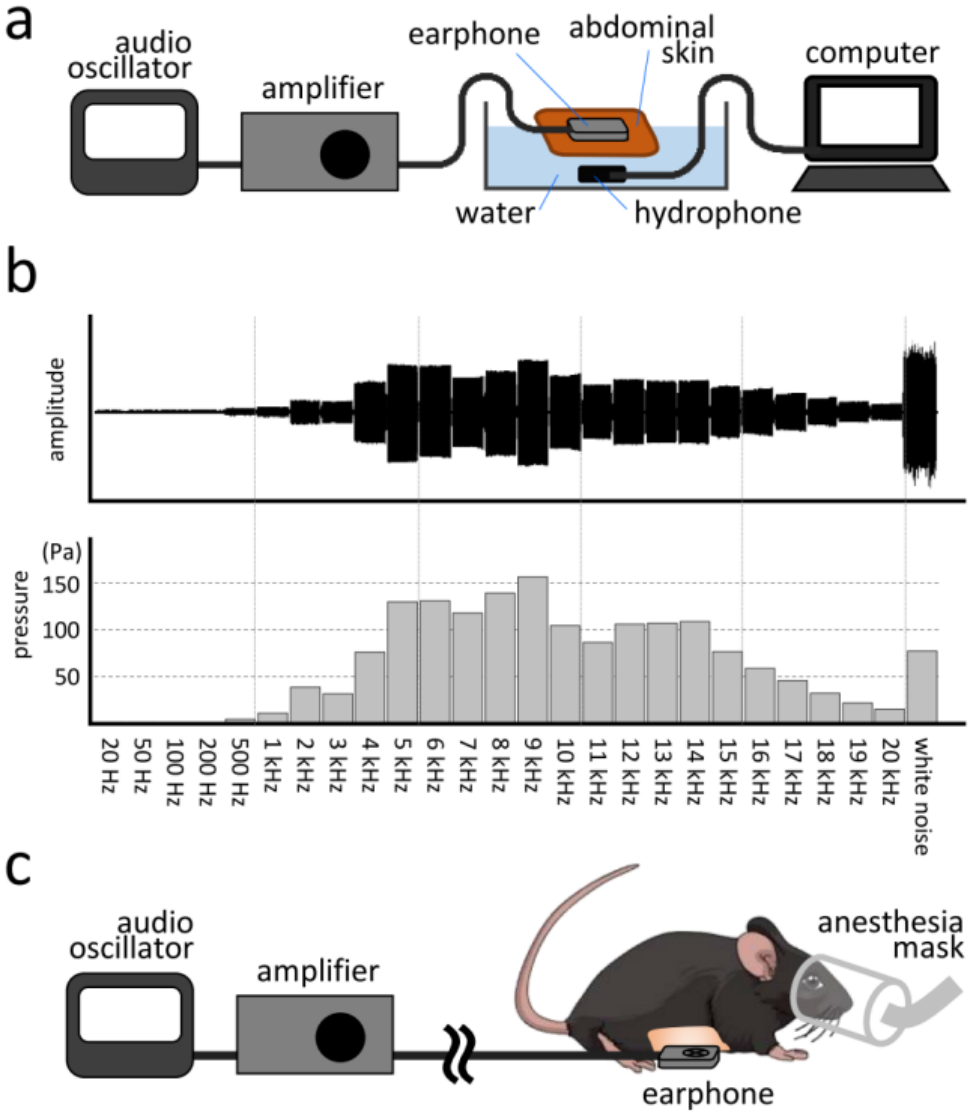
Setup of the acoustic system for living mice. a. Schematic illustration of the quantitative measurement of acoustic transmission through murine abdominal skin. A bone-conducted earphone was used to transmit the acoustic waves output from the audio oscillator through the abdominal skin dissected from mice. A hydrophone was used to record and analyze the acoustic wave under water. b. Amplitude of different frequencies of acoustic waves with a constant output intensity recorded by the hydrophone. The acoustic pressure was calculated by quantifying the root mean square value of the amplitude, as shown in the graph below. c. Illustration of the acoustic system used for mice. The earphone was attached to the abdominal skin of the mice under anesthesia by their body weight. Acoustic stimulation of 10 kHz sine-waved sound at 100 Pa was transmitted for 1 h every day for 6 weeks, together with a high-fat diet feeding.

C57BL/6 mice were depilated on their abdominal skin and placed in a prone position under anesthesia, and their body weight pressed them firmly against the earphone placed underneath (Fig.2c). They were fed with a high-fat (60 cal% fat) diet and subjected to 1 h of acoustic stimulation using the acoustic device every day. After 6 weeks, the mice were dissected, and the adipose tissues were analyzed.

### Effect of acoustic stimulation on developing adipose tissues

After the 6-week experimental duration, body weight of the mice was increased about 16% on average for both acoustically stimulated and silence groups. Time-course of the body weight gain of the mice during the 6-week experimental duration showed a similar increase for both acoustically stimulated and silence groups (Fig.3a). After 6 weeks, the mice were dissected, and adipose and non-adipose tissues were obtained. Among the white adipose tissues (WATs), two visceral white adipose tissues; epididymal WAT (eWAT) and retroperitoneal WAT (rWAT), and two subcutaneous adipose tissues; interscapular WAT (isWAT) and inguinal WAT (ingWAT), were weighed together with the non-adipose tissues including testis, liver, heart and kidney. Abdominal and dorsal subcutaneous adipose tissues (aSAT and dSAT) were also obtained from the skin of each body area. Because the amount of aSAT and dSAT is dependent on the size of the dissected skin, their weights were not analytically compared. When comparing the weight of visceral WATs, which are located close to the acoustic stimulation site, a slight but not fully statistically validated decrease was observed for eWAT, whereas no apparent effect was observed for other adipose and non-adipose tissues (Fig.3b).

**Fig. 3.**
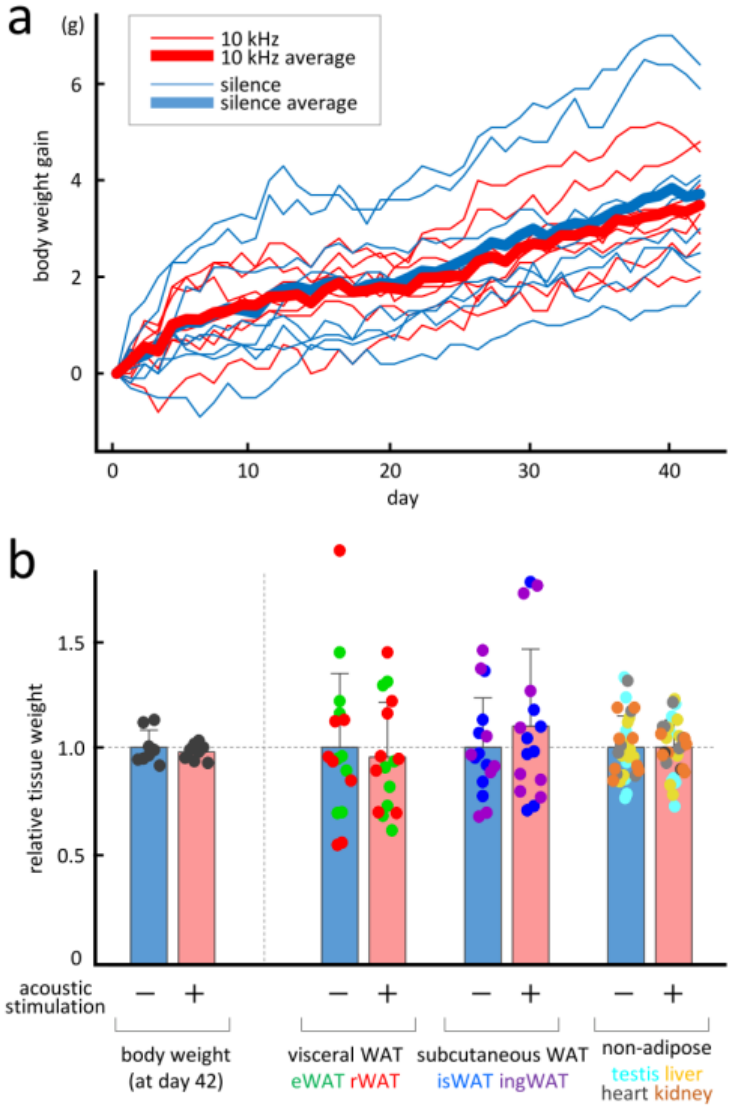
Body and adipose tissue weight changes of the mice under periodic acoustic stimulation. a. Time-course changes in the body weight of mice. Data for the 10 kHz acoustically stimulated (red) and silence (blue) mice are shown, together with the averaged result (thick line). b. Body and adipose tissue weights at the endpoint are summarized in a graph. Two visceral WAT, two subcutaneous WAT, and four non-adipose tissues were isolated from mice on day 42, and their tissue weights were comparatively analyzed. Bars represent +SD from 8 mice samples, and statistical significance of stimulated mice (red) compared with silence (blue) was evaluated using one-way ANOVA followed by Tukey-Kramer’s test.

The cellular properties of each WATs were further analyzed using RT-qPCR and histochemical assays. In the adipogenesis process, *Cebpa* and *Pparg* function as the initial master regulators important for promoting the early stage^13,14^, while fatty acid binding protein 4 (*Fabp4*), a transporter for long-chain fatty acids, and stearoyl-CoA desaturase-1 (*Scd1*), an enzyme for synthesizing monounsaturated fatty acids, play a role in the latter adipocyte maturation stage^15,16^. The expression levels of these genes were analyzed in the eWAT, rWAT, aSAT, and dSAT of acoustically stimulated mice (Fig.4a-d). Although considerable variation was observed due to the differences between individual mice, statistically significant suppression of *Pparg, Fabp4*, and *Scd1* was detected in the eWAT (Fig.4a). The rWAT, the same visceral adipose tissue but located deeper inside the body, showed no statistically significant changes in the marker genes (Fig.4b). aSAT, which is located just above the acoustic stimulation site, also showed clear suppression of *Cebpa, Pparg*, and *Fabp4* genes, while no differences were detected for dSAT (Fig.4c,d). The size of the adipocytes was quantified by imaging H&E staining sections of paraffin-embedded eWAT (Fig.5a). The results revealed a significant decrease of adipocyte cross-sectional area, which accounted for 10.1% on average by acoustic stimulation (Fig.5b). The size distribution showed an apparent decrease in the large cell population, suggesting the effect of acoustic stimulation in suppressing adipocyte development *in vivo* (Fig.5c).

**Fig. 4.**
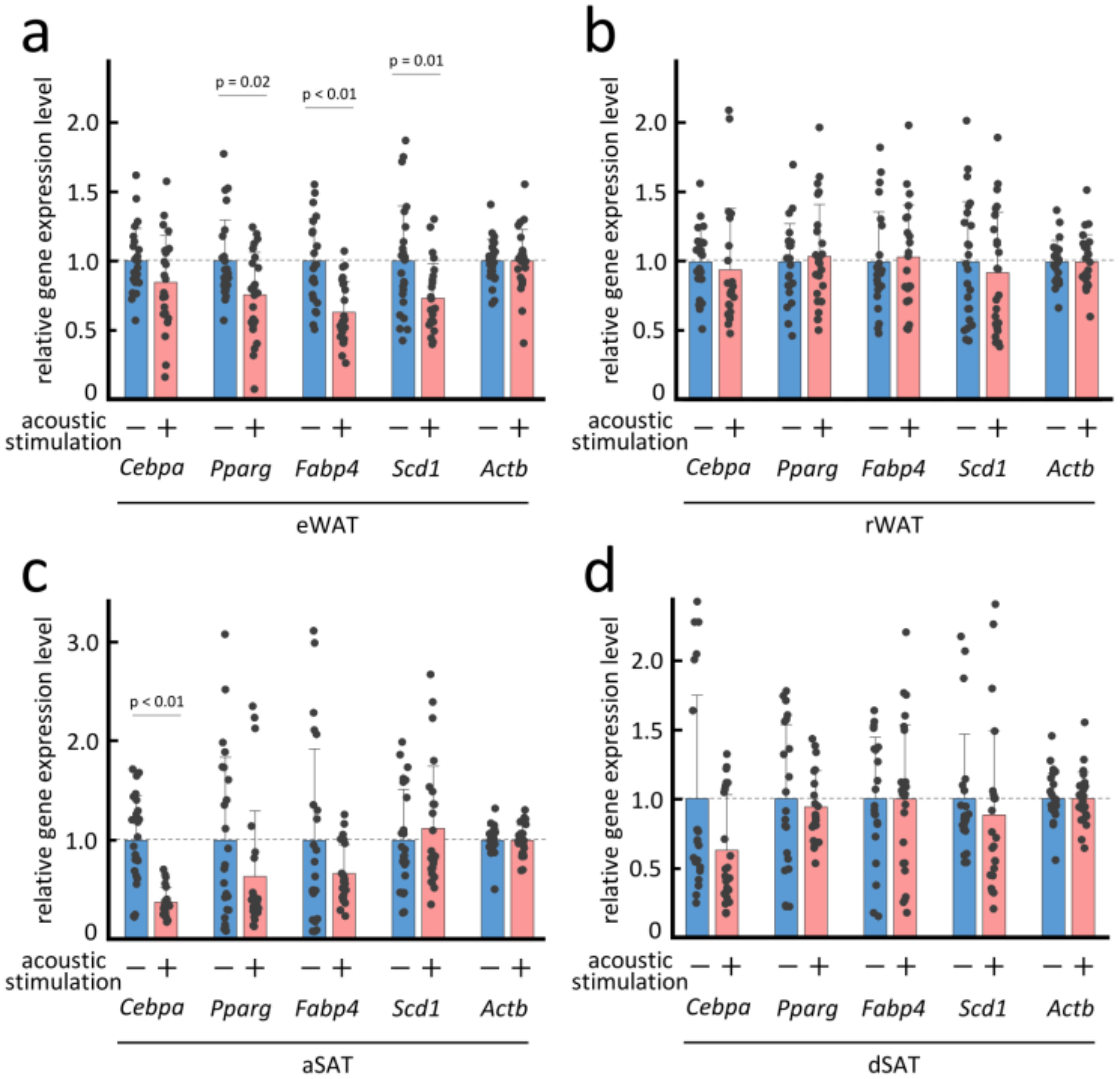
Expression profile of adipogenic marker genes in adipose tissues from acoustically stimulated mice. Total RNA was extracted from a. eWAT, b. rWAT, c. aSAT, d. dSAT, and the expression levels of the early (Cebpa, Pparg) and late (Fabp4, Scd1) adipogenic marker genes were quantified using RT-qPCR. The relative quantification result for the acoustically stimulated sample (red) against silence (blue) is shown in the graph. Bars represent +SD from 3 experimental replicates of 8 mice, and statistical significance was evaluated using one-way ANOVA followed by Tukey-Kramer’s test.

**Fig. 5.**
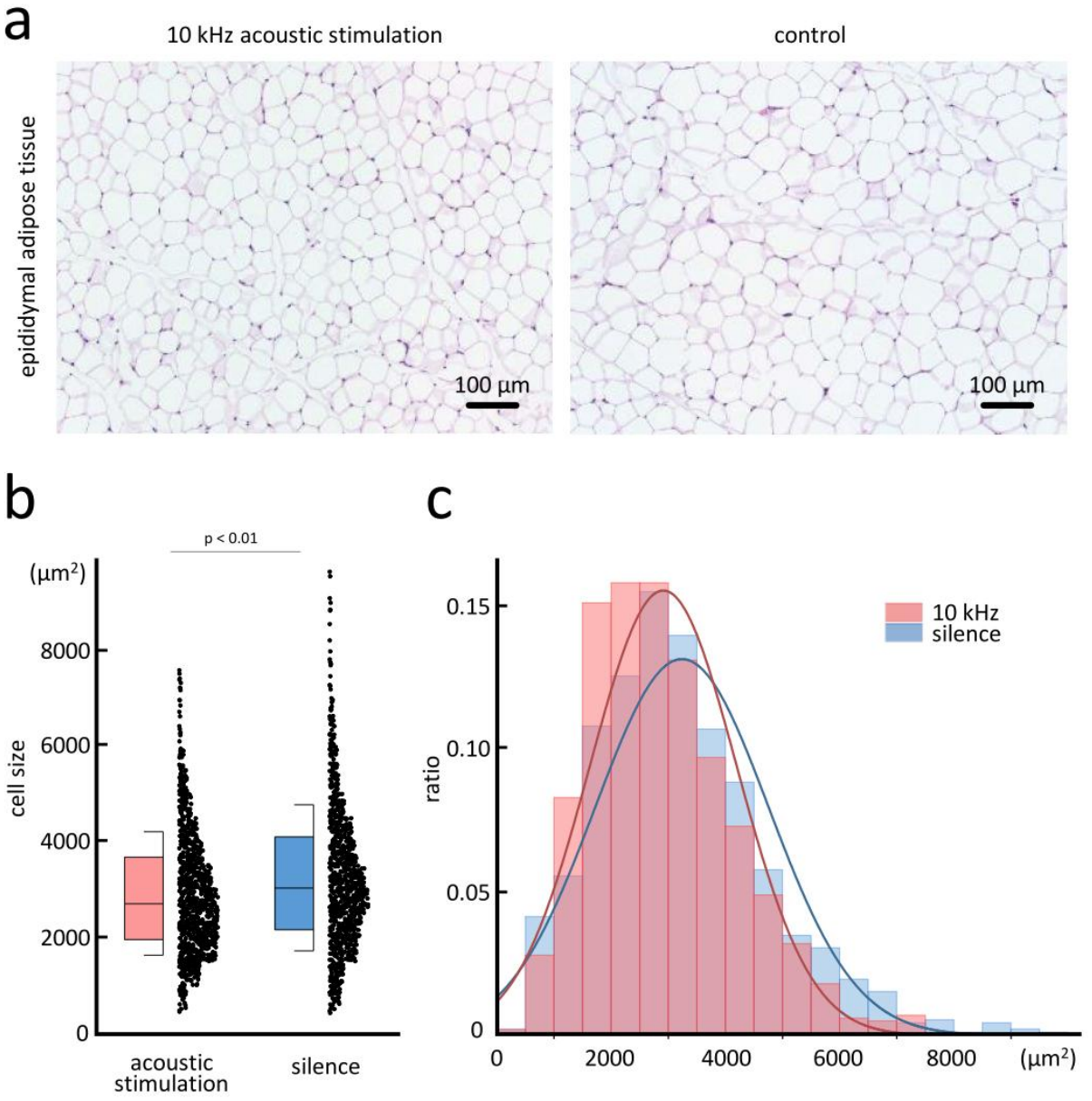
Effect of acoustic stimulation on the size of adipocytes. a. Microscope images of HE-stained eWAT paraffin sections. Images of acoustically stimulated (left) and silent (right) samples from mice with similar eWAT weight and body weight are shown. Scale bars represent 100 µm. b. The sizes of the adipocytes were quantified and statistically analyzed. The total number of the cells analyzed was 999 and 916, and the mean values were 2912.0 and 3238.7 for stimulated and silence samples, respectively. The box represents 25th to 75th percentiles of the data area, and the bars represent ±SD. Statistical significance was evaluated using Mann-Whitney U test. c. Histogram of the cell size distribution of stimulated (red) and silenced (blue) samples.

## Discussion

In this study, we revealed the effect of acoustic stimulation in attenuating adipocyte hypertrophy in living mice, evaluated by quantifying adipogenic marker gene expressions and adipose cell sizes. Although the quantitative results showed high variation due to individual differences among mice, effects of the acoustic stimulation exhibited a correlation with the body weight of the mice for some adipose tissues. When the correlation between marker gene expression levels and the body weight of the mice were analyzed, eWAT and rWAT of the mice with higher body weight tended to be more sensitive to acoustic stimulation (Fig.6). Especially, rWAT showed statistically significant differences in the correlation, implying the effect of acoustic stimulation in suppressing later stage of rWAT development. rWAT is distinct from other adipose tissues in that it contains a mixture of brown and white adipocytes, and the brown-to-white transdifferentiation occurs during the early process of obesity^17^. Taken together with the gene and histological analyses on eWAT (Fig.4a, 5), which is purely composed of white adipose cells, acoustic stimulation acts more on white adipose cells than other types of adipocytes. Alternatively, transmission of acoustic stimulation may be more efficient in heavier mice due to the closer contact with the earphone. In either case, these findings suggest the potential of acoustic techniques in modulating adipose tissue status *in vivo*. To apply this technique to humans, the transmission efficiency of acoustic stimulation must be carefully considered, as the distance to the stimulation site appears to be a significant factor in mice. Investigating the effect of lower frequencies is one of the ways to transmit acoustic stimulation deep inside tissues, as the attenuation of the acoustic wave is proportional to its frequency. Optimization of other conditions, including stimulation time, method and duration must also improve the efficiency of adipose tissue control by this non-invasive technique.

**Fig. 6.**
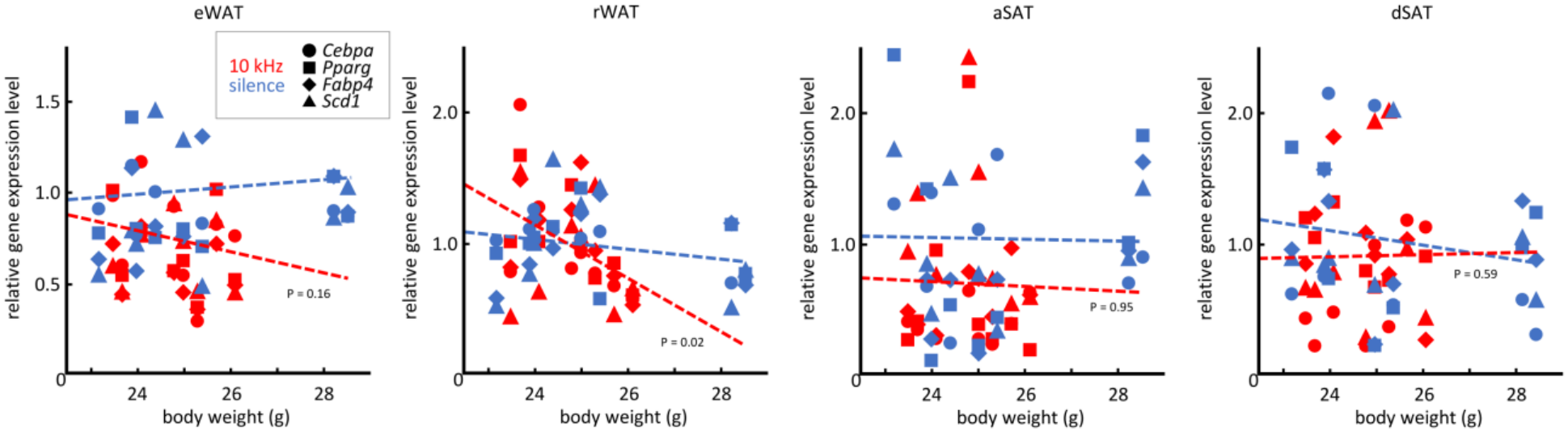
Differences in acoustic effect by body weight. Correlations between body weight and the expression profiles of adipogenic marker genes (Cebpa, Pparg, Fabp4, and Scd1) of eWAT, rWAT, aSAT, and dSAT, are shown for 10 kHz stimulated (red) and silence (blue) mice. The regression lines (dotted lines) were fitted using the least-squares method, and statistical significance was evaluated using simple linear regression analysis.

On the other hand, current experimental condition exposing frequent anesthesia and environmental changes to the mice must be noted as the limitation of this system since it must induced significant stress on them. While high-fat diet administration typically results in a body weight increase exceeding 5 g over a 6-week period^18^, the weight gain observed in this study remained around 3.5 g, with certain individuals demonstrating no weight increase for over a first week. This suggests that the daily 1-hour repeated anesthetic procedures and the associated handlings caused stress on the mice, potentially leading to responses that differed from normal conditions. Future investigations will require strategies to minimize this invasiveness to the mice, such as utilizing a more indirect method for acoustic transmission.

Previous studies have reported that various physical stimuli inhibit adipocyte differentiation. Specifically, it is well characterized that applying mechanical stretch to adipocytes cultured on silicone membranes suppresses adipogenesis by downregulating *Pparg* via the activation of the ERK/MAPK pathway^6,19^. Similarly, cyclic compressive forces has been shown to inhibit adipogenesis by activating *Ptgs2*^*9*^. We have previously demonstrated that *Ptgs2* is one of the major acoustic-sensitive genes^2^; thus, these findings strongly support our hypothesis that acoustic stimulation modulates the state of adipose tissue through cellular physiological responses. Acoustic waves possess distinct advantages over other physical stimuli, notably their ability to non-invasively transmit specific patterns of physical stimulation deep into living tissues. Utilizing this unique characteristic, acoustic stimulation holds broad application potential as a novel stimulation source to trigger unique biological responses.

The subcellular mechanisms underlying the effects of acoustic stimulation revealed in this study require further detailed investigation, considering the discrepancies between *in vitro* models and *in vivo* environments. Unlike the 3T3-L1 cell culture system, where differentiation is forced using adipogenic cocktails, *in vivo* maturation of adipose tissues under a high-fat diet is highly regulated by complex systemic feedback mechanisms. In particular, the extracellular matrix (ECM), composed of proteins such as collagen and fibronectin, acts as a physical barrier that restricts adipocyte hypertrophy, and this morphological regulation plays a critical role in controlling adipogenesis^20,21^. Furthermore, fibronectin maintains the undifferentiated state of adipocytes by anchoring PREF-1, a secreted protein that functions as an adipogenesis inhibitor, to the ECM scaffold^22^. Future studies exploring how acoustic waves, as a mechanical force, interact with this physical barrier of the ECM are expected to provide fundamental insights into the relationship between *in vivo* adipose tissue and acoustic stimulation.

In addition to adipocytes, various other cell types, including osteocytes and myocytes, exhibit sensitivity to physical stimuli. Elucidating how these tissues respond to acoustic stimulation will open new avenues for applying acoustic waves as a biological stimulation source, and also advance our fundamental understanding of how cells within tissues utilize external or internal acoustic waves to orchestrate their own physiological activities.

## Methods

### Sound sources

Single-frequency and noise sound signals were generated using the Tone Generator software (NCH Software, Canberra, Australia), with a sampling rate of 44,100 Hz. A total length of 60 s was repeatedly emitted.

### Sound intensity measurement in water

Sound was acquired in water using a hydrophone (AQH-100, AquaSound, Kobe, Japan) and processed using an Aquafeeler monitoring system (AquaSound, Kobe, Japan) and a digital converter (SE-U33GX, Onkyo, Osaka, Japan). The signal was recorded and analyzed using the SP4Win custom software (NTT Advanced Technology Corporation, Tokyo, Japan) to obtain the root mean square (RMS) value. Considering the sensitivity of the hydrophone to be -207.3 dB re. 1 V/µPa, it detected 15,311 Pa/V. The output with 1 V of a 1 kHz sine-wave standard signal from the Aquafeeler was used for calibration, according to which 1 V = 19929.2 RMS. The sound pressure obtained was 0.768 Pa/RMS using this system. The pressure level obtained under the silent condition was subtracted as the background noise. To measure the acoustic transmission efficiency of the earphone through the mice skin, approximately 2×2 cm of mouse abdominal skin was dissected and the acoustic wave transmitted into water through the skin was recorded by the hydrophone, and the intensity was quantified. Ten earphones, including two bone-conduction types, were tested for screening. Removal of hair from the skin resulted in 1.3 to 1.9 times higher acoustic transmission at any frequency range, the abdominal hair of the mice was removed in the mouse experimental model in this study.

### Cell culture

3T3-L1 preadipocyte cell line was obtained from Japanese Collection of Research Bioresources (JCRB9014, Osaka, Japan). The cells were cultured in Dulbecco’s modified Eagle’s medium (DMEM; D6046, Sigma-Aldrich, St. Louis, MO, USA) supplemented with 10% fetal bovine serum (BCBZ5443, Sigma-Aldrich, St. Louis, MO, USA), penicillin-streptomycin (26253-84, Nacalai Tesque, Kyoto, Japan), and amphotericin B (SV30078.01, Cytiva HyClone, MA, USA) in a cell culture incubator supplemented with 5% CO_2_. The cells were cultured to ∼70% confluence and incubated with MDI differentiation induction medium containing 0.5 mM methylisobutylxanthine (ab120840, Abcam, Cambridge, UK), 1 µM dexamethasone (ab120743, Abcam, Cambridge, UK), and 10 µg/ml insulin (ab123768, Abcam, Cambridge, UK) for 3 days. The medium was then replaced with differentiation-enhancing medium containing 10 µg/ml insulin alone for four additional days.

### Acoustic system for cultured cells

The detailed setup was described before^2^. In short, a vibrational transducer (Mini-shaker Type 4810, Brüel & Kjær, Nærum, Denmark) attached on a laboratory scissor jack was inversely fixed to a small metal shelf. A diaphragm was custom-made with PEEK (Nippon Chemical Screw, Tokyo, Japan). The sound signal was output using a conventional MP3 player, adjusted by an amplifier (AP15d, Fostex, Tokyo, Japan), and input into the transducer. The position of the head of the diaphragm was adjusted for attachment to the culture medium to generate the acoustic waves directly in the medium.

### Mice obesity model and dissection

All experiments in this study were conducted with the approval of the Animal Research Committee, according to the regulations for animal experimentation at Kyoto University (approval no. 17-7-5) and Ritsumeikan University (approval no. BKC2026-001). Seven-week-old male C57BL/6JJmsSlc mice were obtained from Japan SLC, Inc. (Shizuoka, Japan) and acclimated for 1 week. Mice were housed in a room under controlled temperature and humidity conditions, with a 12-hour light/dark cycle, and had free access to food and water. At 8 weeks of age, mice were allocated to the acoustic stimulation and silent control groups. At the same time, the standard chow was replaced with a diet containing 60 kcal% fat (D12492, Research Diets, Inc., New Brunswick, NJ, USA), which was provided ad libitum throughout the 6-week experimental period.

### Acoustic system for mice

Approximately 2 cm × 2 cm area of abdominal hair of eight mice were removed using a hair removal cream (3018904, Veet-Reckitt, Slough, UK) every two weeks. Mice were subjected to anesthesia with isoflurane (095-06573, FUJIFILM Wako Pure Chemical Corporation, Osaka, Japan). During the anesthesia, mice were placed on the earphone and attached to it by their body weight, and were transmitted with 10 kHz acoustic stimulation at 100 Pa for 1 h. The acoustic stimulation was repeated every day for 6 weeks.

### Reverse transcription-coupled quantitative PCR (RT-qPCR) analysis

Total RNA was extracted using the RNeasy kit (74104, Qiagen, Hilden, Germany) and used as a template for RT-qPCR using a One Step SYBR PrimeScript Plus RT-PCR kit (RR096B, Takara Bio, Shiga, Japan) and an RT-qPCR system (LightCycler 96, Roche, Basel, Switzerland). The primer sequences used to detect mouse mRNAs are listed in Table 1. Melting curve analysis was performed to assess the quality of the amplicons, and only single-peak runs were selected. The amounts of loaded templates under each condition were calibrated using the *Actb* mRNA level, and values relative to the mRNA levels from the silent condition were obtained.

**Table 1.**
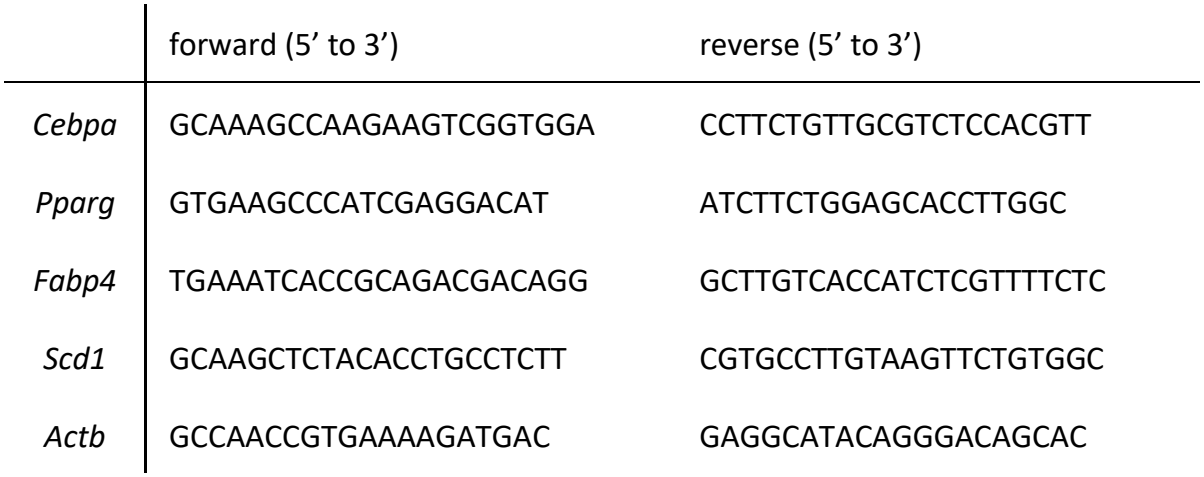
Sequences for the primers used in qPCR analysis. Sets of forward and reverse primers designed to detect each mRNA from mouse cells and tissues.

### Tissue collection

After the 6-week intervention, mice were euthanized by cervical dislocation. eWAT, rWAT, isWAT, ingWAT, aSAT, and dSAT were collected, as well as the control non-adipose tissues including testis, liver, heart, and kidney. Tissues were weighed immediately after excision. Samples used for RNA analysis were snap-frozen with liquid nitrogen and stored at −80 °C, and eWAT used for histological analysis was processed as described below.

### Histochemistry and quantification

eWAT was fixed in 10% neutral-buffered formalin (FUJIFILM Wako Pure Chemical Corporation, Osaka, Japan) for 48 h and subsequently transferred to 70% ethanol. Paraffin embedding, sectioning at 5 µm, and hematoxylin and eosin (H&E) staining were performed by Kyoto Institute of Nutrition & Pathology, Inc. (Kyoto, Japan). Sections were imaged using a BZ-X710 digital microscope (Keyence Corporation, Osaka, Japan). Five different areas of 600 μm × 800 μm sized images were analyzed for 3 mice, processed for smoothing, binarization, eroding, and dilating, followed by the particle detection by the circularity threshold using ImageJ software^23^. All the images were analyzed with the same procedure and the calculated cell size were statistically analyzed.

### Statistical analysis

Normality of the data distribution was evaluated using the Shapiro–Wilk test. One-way ANOVA followed by Tukey-Kramer’s test was applied for normally distributed samples, and non-parametric Mann-Whitney U test was applied for non-normally distributed samples to evaluate statistical significance.

## Data availability

The authors declare that all the data supporting the findings of this study are available in this article and its Supplementary Information files.

## Acknowledgments

We thank Dr. Akihisa Mino and Ms. Satsuki Dodo for technical support. This work was supported by The Hakubi Center for Advanced Research, Kyoto University (to M.K.), L-INSIGHT Program, Kyoto University (to M.K.), JST PRESTO Grant Number JPMJPR24O6 (to M.K.).

## Author Contributions

M.K. designed and performed the experiments, analyzed the data, and drafted the manuscript. H.N. and N.H. performed the experiments and analyzed the data. A.I. designed and supervised the *in vivo* mouse experiments, established the mouse acoustic-stimulation protocol, and interpreted the mouse-derived data. All authors contributed to writing the manuscript.

## Competing Interest Declaration

Authors declare no competing interests.

## Notes

### Competing Interest Statement

The authors have declared no competing interest.

